# *FBLN2* exon 9 skipping shifts fibulin-2 towards its short isoform in systemic sclerosis skin

**DOI:** 10.64898/2026.12.12.773580

**Authors:** Robert Gniadecki, Dylan Hennessey, Mohammed Osman

## Abstract

**Background:** Dysregulated alternative splicing has been implicated in the pathogenesis of systemic sclerosis (SSc) pathogenesis, yet transcriptome-wide splicing analysis of SSc skin has been confined to a single cohort that emphasized intron retention. Because bulk splicing estimates vary with library chemistry, intronic read content, and tissue cellular composition, confound-adjusted multi-cohort analyses are needed to identify reproducible post-transcriptional events.

**Methods:** We quantified splicing with rMATS-turbo and transcript isoforms with Salmon in two public SSc skin RNA-sequencing cohorts: PRESS (48 patients, 33 controls) and the focuSSced tocilizumab trial (36 baseline patients, 14 controls, paired week-48 biopsies). Replicated events were re-tested under two cell-type composition models, related to clinical skin scores and mapped to fibroblast states in a 145,098-cell skin single-cell atlas.

**Results:** Across 49,306 coordinate-matched skipped exons, SSc-associated changes agreed weakly between cohorts (r = 0.147), although agreement exceeded chance (gene-block permutation P < 10^-4^). Intron retention could not be replicated. Of eight events significant in the same direction in both cohorts, only *FBLN2* exon 9 (141 bp, in frame) remained significant under both composition models (P ≤ 0.002). Exon 9 inclusion fell from 0.68 to 0.50 in PRESS and from 0.66 to 0.42 in focuSSced. The change shifts fibulin-2 towards the isoform lacking a calcium-binding EGF-like segment and its N-glycosylation site. In PRESS, lower inclusion accompanied higher modified Rodnan skin score (rho = −0.38, P = 0.009) and local skin score (rho = −0.45, P = 0.002). *FBLN2* was expressed mainly by universal multipotent fibroblasts, but adjustment for a universal-to-myofibroblast axis did not remove the SSc effect. Inclusion did not change over 48 weeks in either trial arm.

**Conclusions:** Cross-cohort replication with composition control isolates *FBLN2* exon 9 skipping as a reproducible, clinically correlated isoform shift in SSc skin.

## Introduction

Systemic sclerosis (SSc) is an immune-mediated connective tissue disease characterised by vasculopathy and fibrosis of the skin and internal organs (Denton and Khanna, 2017; Pope et al., 2023). Transcriptomic profiling of SSc skin biopsies has defined reproducible inflammatory and fibrotic gene-expression signatures (Skaug et al., 2020), and single-cell studies have resolved fibroblast states that distinguish SSc from reparative cutaneous fibrosis (Gniadecki et al., in press). These studies focused on transcript abundance and potential changes in the exon composition of transcripts have received far less attention.

Exon skipping, the exclusion of a coding exon from mature messenger RNA during pre-mRNA splicing, can produce a shorter protein isoform and is a widespread regulatory mechanism in human development, tissue specialisation and cancer progression. Its role in fibrotic skin disease remains largely unexplored. To our knowledge, exon skipping has not been investigated as a disease mechanism in SSc skin. The one transcriptome-wide splicing study of SSc skin analysed alternative splicing reported intron retention as the most prominent altered class in SSc skin and in transforming growth factor-β (TGF-β)-stimulated fibroblasts (Xie et al., 2024).

Quantification of alternative splicing in bulk skin biopsies is confounded by cellular composition and sequencing chemistry, so single-cohort findings may reflect differences in cell mixture or library preparation rather than true post-transcriptional regulation. To identify reproducible exon-skipping changes across distinct technical and clinical settings, we applied a single pipeline to two independent SSc skin cohorts: the Prospective Registry of Early Systemic Sclerosis (PRESS) cohort (Skaug et al., 2020) and baseline and week-48 skin biopsies from the phase 3 focuSSced trial of tocilizumab (Jia et al., 2023; Khanna et al., 2020). We combined event-level and transcript-level quantification with composition adjustment, clinical skin scores, longitudinal trial data and a single-cell atlas of skin fibroblasts (Gniadecki et al, in press). Genome-wide agreement between the cohorts was modest, and prior intron-retention findings were not reproduced. Only one in-frame exon-skipping event, in the extracellular matrix glycoprotein fibulin-2 (*FBLN2* exon 9), was consistently observed across both cohorts, remained significant after composition adjustment, and tracked clinical skin involvement.

## Results

### Genome-wide exon-skipping changes agree weakly but above chance between cohorts

Differential splicing analysis identified between 25 and 632 events per splicing class (FDR < 0.05 and |ΔPSI| > 0.1) in each cohort (Supplementary Table S1). To determine whether SSc-associated exon skipping reproduced across independent patient populations, we matched skipped-exon (SE) events between cohorts by exact genomic coordinates (Figure 1a). Of 68,845 matched events covered by at least 20 junction reads in both cohorts, 19,539 (28.4%) had a ΔPSI of zero in at least one cohort (reflecting invariant exon inclusion) and were excluded from concordance analysis.

**Figure 1.**
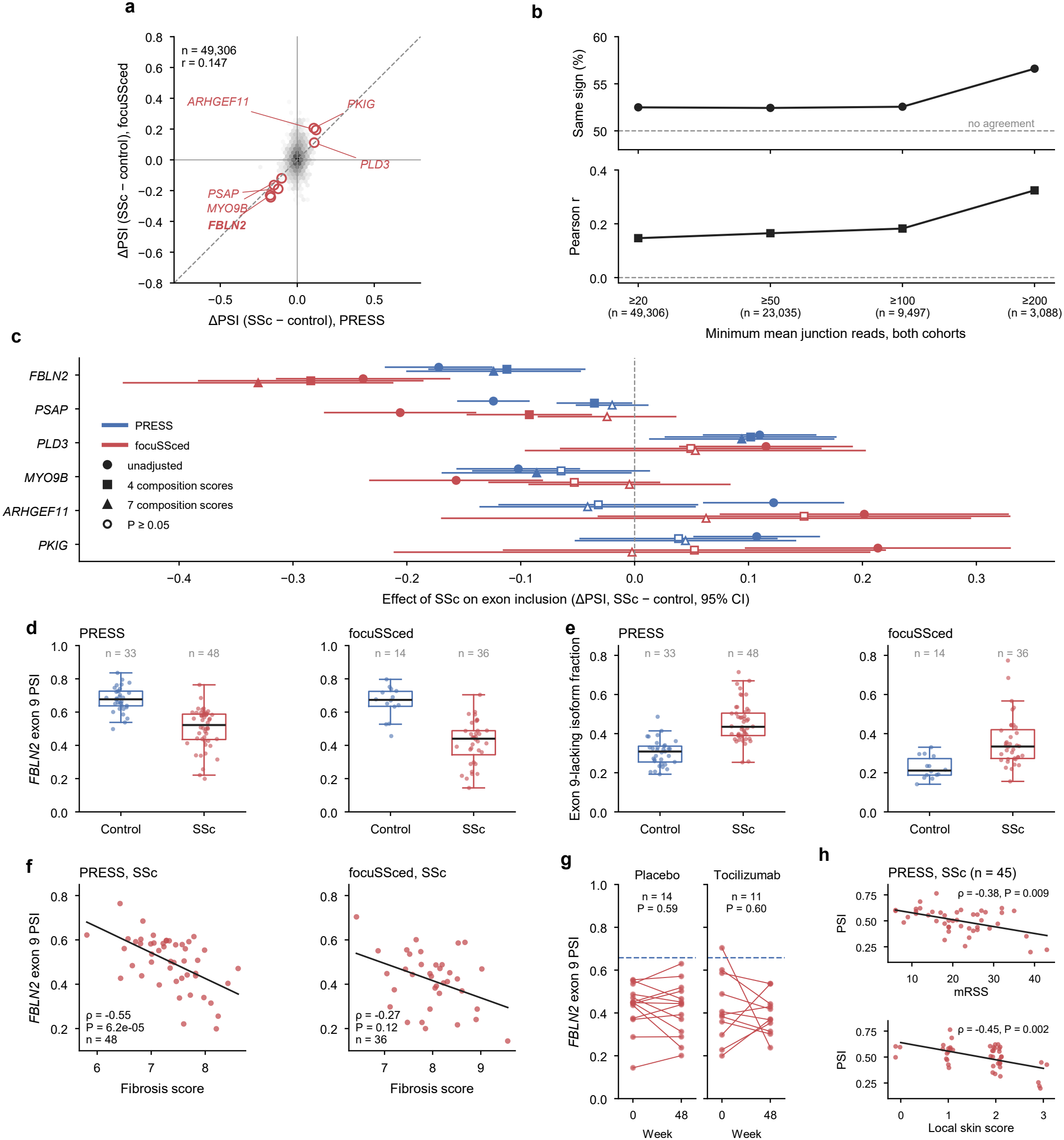
Cross-cohort replication of exon skipping in SSc skin isolates *FBLN2* exon 9. **(a)** ΔPSI (SSc minus control) for coordinate-matched skipped-exon events (≥ 20 junction reads and non-zero ΔPSI in both cohorts). Open circles mark the eight events in six genes with FDR < 0.05 and |ΔPSI| > 0.1 in the same direction in both cohorts (sign concordance *P* < 10^−4^ vs. 10,000 gene-block sign-flip permutations). **(b)** Directional concordance (top) and Pearson *r* (bottom) by minimum mean junction coverage (dashed lines, null expectation). **(c)** SSc effect on exon inclusion for the six replicated genes (principal 141-bp event for *FBLN2*), unadjusted (circles) or adjusted for four (squares) or seven (triangles) composition scores (bars, 95% CIs; open symbols, *P* ≥ 0.05). **(d)** *FBLN2* exon 9 PSI by cohort and diagnosis. **(e)** Proportion of *FBLN2* abundance assigned by Salmon to the exon 9–lacking isoform (ENST00000295760). **(f)** Exon 9 PSI versus fibrosis score (*COL1A1, COL1A2, COL3A1, POSTN, ACTA2, CCN2, TGFB1*) in SSc patients (Spearman ρ). **(g)** Exon 9 PSI at baseline and week 48 in focuSSced placebo (*n* = 14 pairs) and tocilizumab (*n* = 11 pairs) arms (dashed line, control mean; paired *t*-test). **(h)** Exon 9 PSI versus modified Rodnan skin score (top) and local biopsy-site skin score (bottom) in PRESS (*n* = 45). Box plots show median and IQR (whiskers, 1.5 × IQR; points, individual samples). PRESS: 33 controls, 48 SSc; focuSSced: 14 controls, 36 untreated baseline SSc. PSI values are not compared between cohorts due to library and intronic content differences.

Across the remaining 49,306 events, ΔPSI correlated weakly between cohorts (Pearson r = 0.147), with 52.5% of events changing in the same direction compared with a marginal expectation of 50.1%. Although modest in magnitude, this directional concordance exceeded all 10,000 gene-block sign-flip permutations (null maximum, 51.1%; P < 10^−4^; Supplementary Table S2). Agreement increased with junction read coverage, reaching r = 0.324 and 56.6% directional concordance among the 3,088 events covered by at least 200 reads in both cohorts (Figure 1b), and rose to 66.3% among the 877 events with |ΔPSI| > 0.1 in either cohort.

Events reaching statistical significance in one cohort also tended to shift in the same direction in the other, holding for 64.9% of 664 testable events from PRESS into focuSSced (P = 1.3 × 10^-14^) and 59.8% of 493 events in the reverse direction (P = 1.4 × 10^-5^; Supplementary Figure S1c). Together, these analyses demonstrate a reproducible exon-skipping signal across cohorts that strengthens with sequencing depth and effect size, even though overall genome-wide agreement remains modest.

### Intron retention does not replicate between cohorts

We next asked whether the excess of intron retention previously reported in SSc skin (Xie et al., 2024) reproduced in either cohort. Strikingly, the two cohorts showed opposite directional biases: in focuSSced, 66.5% of significant retained-intron (RI) events exhibited higher retention in SSc, whereas in PRESS, 72.2% exhibited higher retention in controls (Supplementary Figure S1b). Furthermore, retained-intron events significant in one cohort shifted in the same direction in the other no more often than expected by chance, 48.9% from PRESS into focuSSced (P = 0.77) and 47.2% in the reverse direction (P = 0.17; Supplementary Figure S1c).

Both cohorts were sequenced from rRNA-depleted total RNA, so poly(A) selection cannot account for this discordance. However, baseline intron retention differed substantially between cohorts: median control PSI for retained introns was 0.956 in PRESS versus 0.818 in focuSSced, whereas median control PSI for skipped exons was nearly identical at 0.984 and 0.987 (Supplementary Figure S1d). Salmon transcriptome mapping rates were likewise discordant, approximately 43% in PRESS versus 88% in focuSSced, consistent with a higher intronic read fraction in PRESS. Consequently, intron retention proved far more sensitive to cohort-specific differences in intronic read content than exon skipping, explaining its failure to replicate.

### Composition adjustment isolates *FBLN2* exon 9 skipping

Requiring the same SE event to reach FDR < 0.05 and |ΔPSI| > 0.1 in the same direction in both cohorts narrowed the candidates to eight events in six genes, *ARHGEF11, FBLN2, MYO9B, PKIG, PLD3* and *PSAP* (Figure 1a; Supplementary Table S3a). Because the primary focuSSced rMATS analysis included longitudinal repeat biopsies (baseline and week 48), we re-tested these eight events using a single baseline biopsy per subject to ensure sample independence. In this baseline-only analysis, all three *FBLN2* events remained significant (FDR ≤ 0.004), as did *PSAP* and *MYO9B*, whereas *PLD3, ARHGEF11*, and *PKIG* did not reach FDR < 0.05 (Supplementary Table S3d).

SSc biopsies differed from controls in composition. Macrophage, T-cell, plasma-cell and endothelial scores were higher and keratinocyte scores lower in SSc in both cohorts (Mann–Whitney P < 0.001 for each; Supplementary Table S3c). The fibroblast score was higher in SSc in PRESS (P = 5.1 × 10^-6^) but not in focuSSced (P = 0.28), and the myofibroblast score was higher in focuSSced (P = 2.0 × 10^-5^) but not significantly in PRESS (P = 0.084).

To determine which candidate splicing events were independent of these cellular shifts, we re-tested the six genes under the four-score and seven-score composition models (Figure 1c; Supplementary Table S3b). *FBLN2* was the only gene that remained significant in both cohorts under both models. For the principal 141-bp *FBLN2* event, the unadjusted effect of SSc on exon 9 PSI was −0.172 in PRESS and −0.238 in focuSSced. After adjustment under the four-score and seven-score models, respectively, the effect remained −0.112 (P = 0.0016) and −0.124 (P = 0.0018) in PRESS and −0.284 and −0.331 in focuSSced (P = 6.0 × 10^-7^ and 1.3 × 10^-6^, respectively).

By contrast, the effects of *ARHGEF11, MYO9B*, and *PKIG* attenuated by 16% to more than 100% after adjustment, with the *ARHGEF11* effect reversing sign in PRESS. Only *MYO9B* remained nominally significant, in PRESS under the seven-score model (P = 0.042), whereas all other adjusted *P* values for these three genes were ≥ 0.10, consistent with a compositional origin. *PLD3* remained significant in PRESS (P = 0.008 and 0.023) but not in focuSSced (P = 0.39 and 0.47).

PSAP encodes prosaposin, and the replicated event is a 9-bp microexon (ENSE00003775491) encoding a Gln-Asp-Gln insertion within saposin B. This microexon is included in most prosaposin mRNA in cultured skin fibroblasts and alters saposin B lipid-binding specificity and prosaposin sorting (Lamontagne and Potier, 1994; Madar-Shapiro et al., 1999). After composition adjustment, the PSAP effect attenuated by 55% to 88%; it remained significant under the four-score model in PRESS and focuSSced (*P* = 0.034 and 0.0013, respectively) but not under the seven-score model (*P* = 0.21 and 0.42), marking it as a specification-dependent candidate. Overall, FBLN2 exon 9 was the only replicated event robust to the choice of composition model across both cohorts.

### *FBLN2* exon 9 skipping shifts fibulin-2 towards its short isoform

The replicated FBLN2 event is a 141-bp in-frame cassette exon (ENSE00001075645; chr3:13,621,775–13,621,915, plus strand) corresponding to internal exon 9 of the Ensembl canonical transcript ENST00000404922 (1,231 amino acids; UniProt P98095 isoform 2). Its exclusion generates the 1,184-residue isoform encoded by ENST00000295760, the UniProt canonical isoform 1 (Supplementary Figure S2a). Notably, three of the eight replicated rMATS events represent alternative boundary definitions of this same cassette exon (174, 141, and 133 bp) that share a single exon-skipping junction (chr3:13,619,831–13,626,445) and therefore reflect one underlying splicing event (Supplementary Figure S2b).

Exon 9 encodes 47 amino acids inserted after Glu-718 (UniProt VSP_041404), forming a calcium-binding EGF-like module with six cysteines, an N-terminal DQDEC motif, and a single N-glycosylation sequon (…CVNHTV…; Supplementary Figure S2c). In gastrointestinal cancer cells, loss of this exon 9 N-glycan impairs fibulin-2 folding, stability, and secretion (Funayama et al., 2025).

In bulk skin, mean exon 9 PSI decreased from 0.676 in controls to 0.502 in SSc within PRESS and from 0.658 to 0.417 within focuSSced (Figure 1d). Independent transcript-level quantification with Salmon confirmed a reciprocal increase in the fraction of FBLN2 transcripts assigned to the exon 9–lacking isoform, rising from 0.303 to 0.456 in PRESS and from 0.225 to 0.359 in focuSSced (Figure 1e). Beta-binomial regression of junction counts adjusted for cellular composition covariates further confirmed reduced exon 9 inclusion, with log-odds of −0.49 in PRESS (*P* = 4 × 10^−4^) and −1.07 in focuSSced (*P* = 7 × 10^−8^; overdispersion, 0.033 and 0.039, respectively).

By contrast, total FBLN2 expression, measured as log_2_(TPM + 1), shifted in opposite directions between cohorts, increasing in SSc within PRESS (mean difference, +0.23; *t*-test *P* = 0.04, Mann–Whitney *P* = 0.11), but decreasing within focuSSced (−0.84; *t*-test *P* = 4 × 10^−4^). Thus, the reproducible alteration across both cohorts is specifically a shift in isoform proportion toward the short, exon 9–lacking isoform rather than a uniform change in total FBLN2 abundance.

### *FBLN2* exon 9 skipping correlates with molecular fibrosis signatures and clinical skin scores

Within SSc patients, exon 9 PSI correlated inversely with the fibrosis transcript score in PRESS (*ρ* = −0.55, *P* = 6.2 × 10^−5^, *n* = 48), with a consistent inverse trend in focuSSced (*ρ* = −0.27, *P* = 0.12, *n* = 36; Figure 1f). Clinical skin scores were available in PRESS only, where lower exon 9 inclusion was associated with higher modified Rodnan skin score (mRSS; *ρ* = −0.38, *P* = 0.009, *n* = 45) and higher local skin score at the biopsy site (*ρ* = −0.45, *P* = 0.002; Figure 1h).

Notably, both clinical correlations with exon 9 PSI were stronger than those observed for the fibrosis transcript score itself (*ρ* = 0.22, *P* = 0.14 for mRSS; *ρ* = 0.35, *P* = 0.02 for local skin score; Supplementary Table S4a). Each standard deviation increase in mRSS (8.7 units) corresponded to a −0.058 change in exon 9 PSI (*P* = 7 × 10^−4^). This association remained significant after joint adjustment for disease duration, the four composition scores, and the fibrosis transcript score (*β* = −0.031, *P* = 0.034; beta-binomial *P* = 0.013), as well as after adjustment for the bulk universal-to-myofibroblast axis alone (*P* = 0.005), though it attenuated (*P* = 0.09) when that axis was entered simultaneously with disease duration, composition scores, and the fibrosis score (Supplementary Table S4b).

### *FBLN2* is predominantly expressed by universal fibroblasts, independent of state-driven exon 9 shifts

To identify the dermal cell populations expressing *FBLN2*, we analyzed 145,098 fibroblasts across 78 single-cell RNA-sequencing libraries. *FBLN2* expression was higher in universal fibroblasts than in differentiated fibroblasts in every donor in normal skin (28 of 28 donors; median log_2_ ratio, 3.65; *P* = 7.5 × 10^−9^) and SSc (33 of 33 donors; median log_2_ ratio, 5.48; *P* = 2.3 × 10^−10^), as well as in all scar and keloid donors (Figure 2a; Supplementary Table S4d). This enrichment persisted within reticular, superficial, and contractile fibroblast subtypes (Figure 2b,c) and increased progressively across CytoTRACE 2 developmental potency tiers (Supplementary Table S4g).

**Figure 2.**
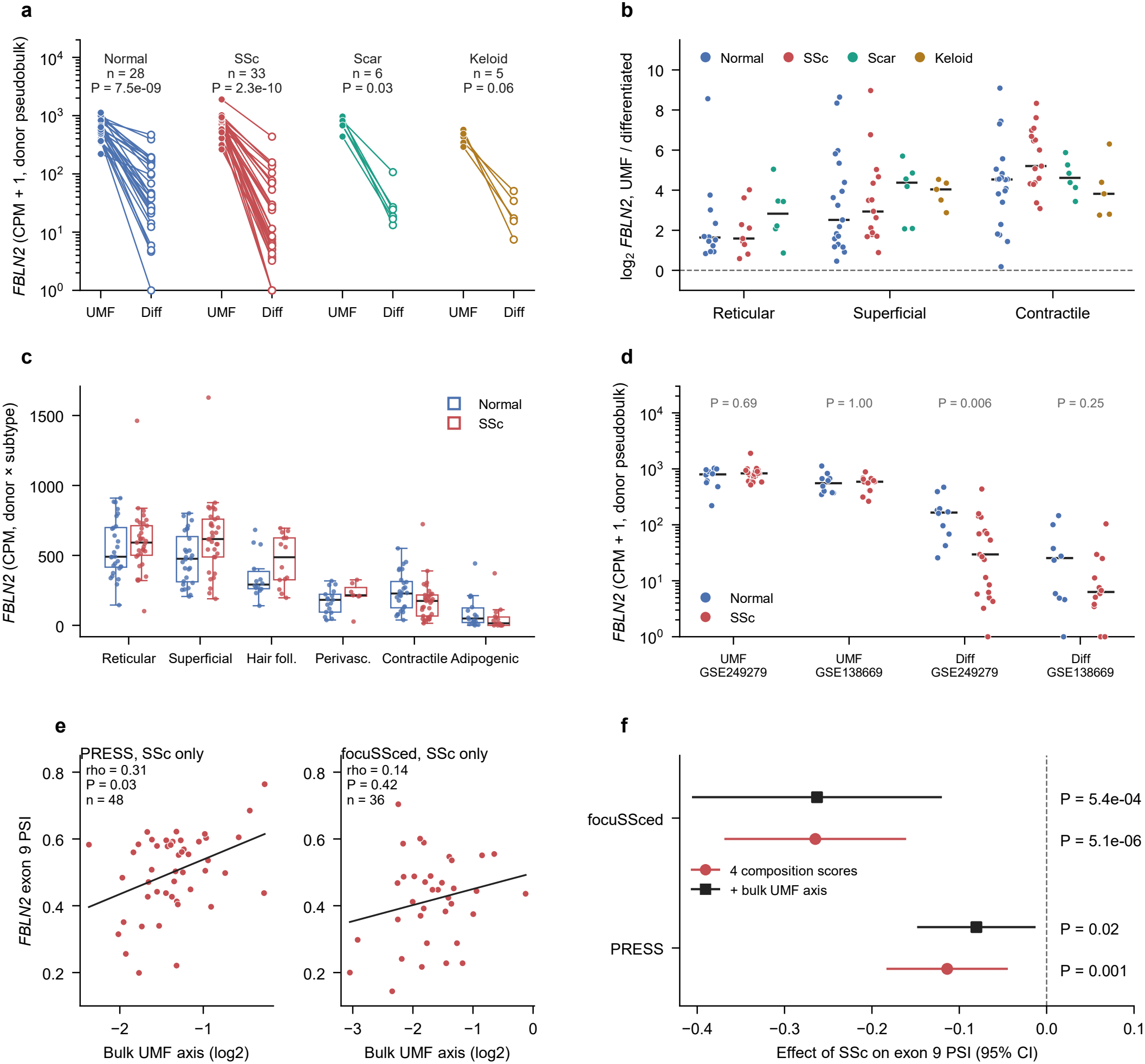
FBLN2 is enriched in universal fibroblasts, and fibroblast state shifts do not account for exon 9 skipping. Single-cell data: 145,098 fibroblasts across 78 libraries from five 10x Genomics 3′ datasets. Universal multipotent fibroblasts (UMF) and differentiated (Diff) cells represent the top and bottom within-donor terciles, respectively, of both a UMF-to-myofibroblast marker ratio and CytoTRACE 2 score (expression in donor pseudobulk CPM). (a) FBLN2 in UMF (filled) versus Diff cells (open) per donor (paired Wilcoxon P). (b) Log_2_ UMF-to-Diff FBLN2 ratio within reticular, superficial, and contractile subtypes per donor (bars, medians). (c) FBLN2 across annotated fibroblast subtypes in normal and SSc skin. (d) FBLN2 in UMF and Diff cells comparing SSc versus normal skin by dataset (Mann–Whitney P; 10x chemistry confounded with diagnosis in GSE249279). (e) Bulk exon 9 PSI versus the bulk UMF axis - log_2_(summed CPM of *CD34, COL15A1, SCARA5, SEMA3C* / *TAGLN, MYH11, POSTN, THY1*) - in SSc patients (Spearman ρ = 0.94 with the single-cell axis). (f) SSc effect on exon 9 PSI adjusted for four composition scores without (circles) and with (squares) the bulk UMF axis (bars, 95% CIs).

Within universal fibroblasts, *FBLN2* expression did not differ between SSc and normal skin in either SSc dataset (log_2_ fold difference, 0.06 and 0.09; *P* = 0.69 and 1.00, respectively; Figure 2d). In differentiated fibroblasts, FBLN2 was lower in SSc within GSE249279 (*P* = 0.006), a dataset in which 10x Genomics chemistry is confounded with disease diagnosis, and did not differ significantly in GSE138669 (*P* = 0.25).

Because universal fibroblasts account for the vast majority of dermal *FBLN2* expression, depletion of this progenitor-like population during fibrosis could theoretically shift bulk isoform proportions. Indeed, bulk exon 9 PSI correlated modestly with the bulk universal-to-myofibroblast axis in PRESS (*ρ* = 0.31, *P* = 0.03) but not in focuSSced (*ρ* = 0.14, *P* = 0.42; Figure 2e). Crucially, when this axis was added as a covariate to the four-score composition model, the SSc-associated reduction in exon 9 PSI remained statistically significant in both cohorts (*β* = −0.081, *P* = 0.018 in PRESS; *β* = −0.263, *P* = 5.4 × 10^−4^ in focuSSced; Figure 2f). Thus, the *FBLN2* isoform shift is not simply an artifact of a bulk population shift from universal toward differentiated fibroblasts.

### *FBLN2* exon 9 skipping persists through week 48 and is not explained by bulk splicing factor expression

In focuSSced, exon 9 inclusion did not change significantly between baseline and week 48 in either the placebo arm (mean paired change, −0.013; *P* = 0.59; *n* = 14 pairs) or the tocilizumab arm (−0.031; *P* = 0.60; *n* = 11 pairs), remaining persistently below the healthy control mean of 0.658 (Figure 1g) despite clinical skin score improvements in both trial arms (Khanna et al., 2020).

To explore upstream regulatory mechanisms, we next tested a curated panel of 48 RNA-binding proteins and splicing factors; none was significantly associated with exon 9 PSI at FDR < 0.05 with consistent directionality across both cohorts (Supplementary Table S4c). Specifically, CELF2 reached nominal significance (*P* = 0.01) in both cohorts but with opposite signs, whereas RBFOX2 showed a positive association in both cohorts that reached significance in PRESS only. Overall, candidate splicing regulators were no more strongly correlated with exon 9 PSI than a set of 65 comparator genes (median |*ρ*| = 0.14 vs. 0.13 in PRESS).

## Discussion

By applying a uniform analytical pipeline to two independent SSc skin cohorts and adjusting for cellular composition, this study isolates a single reproducible, clinically correlated exon-skipping event: the shift of *FBLN2* toward its exon 9–lacking isoform.

Our findings demonstrate that single-cohort splicing discoveries in bulk skin require both cross-cohort replication and cellular composition control. Although genome-wide exon-skipping changes agreed between cohorts more often than expected by chance, with concordance increasing alongside junction coverage and effect size, the overall correlation was modest. Moreover, the global intron-retention excess previously reported in single-cohort SSc skin (Xie et al., 2024) reversed direction between PRESS and focuSSced. Whereas skipped-exon baselines were closely matched across cohorts, control retained-intron inclusion and Salmon transcriptome mapping rates diverged markedly, indicating that retained-intron estimates in bulk skin are highly sensitive to library and intronic read content. Similarly, among the six genes with replicated exon skipping, *ARHGEF11, MYO9B*, and *PKIG* lost significance after composition adjustment and *PSAP* proved sensitive to model specification, consistent with a predominantly compositional origin for most candidates.

*FBLN2* exon 9 skipping passed each of these analytical filters. Fibulin-2 is a secreted extracellular matrix glycoprotein, and the exon 9–encoded calcium-binding EGF-like module harbors a single N-glycosylation site. In gastrointestinal cancer cells, this N-glycan is required for proper fibulin-2 folding, stability, and secretion, and exon 9 exclusion promotes extracellular fibronectin accumulation and cell adhesion (Funayama et al., 2025). Conversely, in nasopharyngeal carcinoma, the short fibulin-2 isoform predominates in normal tissue and exhibits anti-angiogenic and tumor-suppressive activity (Law et al., 2012), underscoring that the functional consequences of exon 9 splicing are context-dependent. In SSc skin, universal fibroblasts maintained total FBLN2 transcription while bulk tissue shifted toward the short isoform in proportion to local clinical skin severity and fibrotic gene expression, raising the possibility that impaired fibulin-2 secretion or altered matrix assembly contributes to dermal fibrosis.

Exon 9 inclusion also remained reduced over 48 weeks in both arms of the focuSSced trial. Because focuSSced did not meet its primary mRSS endpoint, showing clinical improvement in both arms with a nonsignificant between-arm difference (Khanna et al., 2020), and only 11 paired tocilizumab biopsies were available, this persistent reduction in PSI cannot establish molecular resistance to interleukin-6 receptor blockade. Rather, it demonstrated that the FBLN2 isoform shift persisted longitudinally over 48 weeks even as clinical skin scores improved.

Several limitations of this study should be noted. First, as a computational reanalysis of public datasets without matched protein measurements, the effects of exon 9 skipping on fibulin-2 glycosylation, secretion, and matrix deposition in human skin remain inferred from epithelial cancer models (Funayama et al., 2025). Second, cellular composition adjustment relied on marker-gene signature scores rather than full cell-type deconvolution, and the bulk universal-to-myofibroblast axis was derived from an eight-gene signature. Third, clinical skin scores were available in PRESS only. Fourth, because 3′-biased single-cell libraries do not span exon 9 and no regulator in our 48-gene panel tracked exon 9 inclusion across both cohorts, neither the exact fibroblast subpopulation harboring the splice switch nor its upstream trans-acting regulator is yet defined. Targeted RT-PCR spanning exons 8 to 10 in sorted SSc and control fibroblasts, or full-length single-cell RNA sequencing, will be needed to localize the switch at cellular resolution. Finally, paired intracellular lysate and conditioned-medium assays in primary SSc and healthy dermal fibroblasts, with and without TGF-β1 stimulation, will directly test whether profibrotic signaling drives *FBLN2* exon 9 skipping and impairs fibulin-2 secretion in human skin.

## Materials and methods

### Bulk RNA-sequencing cohorts

We analysed two public SSc skin RNA-sequencing cohorts. PRESS (GEO GSE130955) comprises first skin biopsies from 48 patients with early diffuse cutaneous SSc and 33 healthy controls, sequenced as 2 × 76 bp paired-end rRNA-depleted total RNA libraries (TruSeq Stranded Total RNA Gold) (Skaug et al., 2020). Clinical variables were parsed from the GEO series matrix as key–value pairs, because characteristic fields are not aligned between samples. They included disease duration, modified Rodnan skin score (mRSS; recorded for 45 of 48 patients) and the local skin score at the biopsy site.

focuSSced (GEO GSE231692) comprises 14 healthy controls and 62 SSc libraries from 37 subjects with diffuse cutaneous SSc, sequenced as single-end rRNA-depleted total RNA libraries (TruSeq Stranded Total RNA) with read lengths of 50 to 100 bp (Jia et al., 2023; Khanna et al., 2020). The SSc libraries comprise 36 Day 1 baseline biopsies from 36 distinct subjects and 26 week-48 biopsies, of which 25 are paired with a baseline biopsy (14 placebo, 11 tocilizumab). Placebo and tocilizumab baseline biopsies were pooled, because no splicing event separated the two arms at baseline in any event class (Supplementary Table S1). Case–control comparisons in focuSSced used the 36 baseline biopsies unless stated otherwise.

### Alignment and splicing quantification

Reads were trimmed with fastp (Chen et al., 2018) and aligned to GRCh38 with STAR (Dobin et al., 2013) using the Ensembl release 113 annotation. Five classes of alternative splicing event (skipped exon, SE; retained intron, RI; mutually exclusive exons, MXE; alternative 5′ and 3′ splice sites, A5SS and A3SS) were quantified with rMATS-turbo 4.3.0 (Shen et al., 2014) from uniquely mapped reads, counting junction and exon-body reads (JCEC). Settings were reverse-stranded libraries, novel splice sites enabled and variable read length allowed, with a nominal read length of 75 bp for PRESS and 50 bp for focuSSced.

In focuSSced, the rMATS case–control run compared the 14 controls with all 62 SSc libraries, which treats repeat biopsies as independent observations. We therefore repeated every focuSSced case–control test with one baseline biopsy per subject (14 controls, 36 SSc), using a Mann–Whitney test on per-sample percent spliced in (PSI) with Benjamini–Hochberg correction, and used baseline biopsies only for every per-sample model. Transcript abundances were estimated with Salmon 1.10.2 (Patro et al., 2017) with 30 bootstraps against Ensembl 113, retaining retained-intron and nonsense-mediated decay biotypes. The *FBLN2* short-isoform fraction is the transcripts per million (TPM) of ENST00000295760 divided by the summed TPM of all *FBLN2* transcripts.

### Cross-cohort concordance and gene-block permutation

SE events were matched between cohorts by exact genomic coordinates and filtered to mean junction coverage of at least 20 reads in both cohorts (68,845 matched events). Events with an inclusion-level difference (ΔPSI, SSc minus control) of exactly zero in either cohort were excluded from concordance measures, leaving 49,306 informative events. Agreement was measured by Pearson correlation of ΔPSI and by the percentage of events with the same sign, at minimum coverage of 20, 50, 100 and 200 reads. To test sign concordance while allowing for correlation between exons of the same gene, we performed 10,000 gene-block sign-flip permutations, inverting the signs of all events of a gene together with probability 0.5 in one cohort. Directional replication of events significant in one cohort (FDR ≤ 0.05) was tested in the other cohort with a binomial test against 50%.

### Composition adjustment and beta-binomial modelling

Cell-type marker scores were computed for each biopsy as the mean log_2_(TPM + 1) of lineage markers: fibroblast (*COL1A1, COL1A2, COL3A1, DCN, LUM, PDGFRA*), myofibroblast (*ACTA2, MYH11, MYL9, NOTCH3, TAGLN*), keratinocyte (*KRT1, KRT2, KRT5, KRT10, KRT14, KRT15*), endothelial (*CDH5, CLDN5, PECAM1, VWF*), macrophage (*AIF1, CD14, CD163, CD68, ITGAM, LYZ*), T cell (*CCL5, CD2, CD3D, CD3E, CD8A*), B cell (*CD79A, MS4A1*), plasma cell (*IGHG1, IGKC, MZB1*) and mast cell (*CPA3, MS4A2*). Scores were compared between SSc and control biopsies with the Mann–Whitney test.

SE events with FDR < 0.05 and |ΔPSI| > 0.1 in the same direction in both cohorts were re-tested by linear regression of per-sample PSI on diagnosis under two covariate sets. The four-score model entered fibroblast, keratinocyte and endothelial scores and an immune score, the mean of the macrophage, T-cell, B-cell, plasma-cell and mast-cell scores. The seven-score model entered fibroblast, myofibroblast, keratinocyte, endothelial, macrophage, T-cell and plasma-cell scores separately. Attenuation is one minus the ratio of the adjusted to the unadjusted effect.

To account for bounded PSI values and unequal read depth, *FBLN2* exon 9 inclusion was also modelled by maximum-likelihood beta-binomial regression of junction counts. The inclusion count was the inclusion junction count (IJC), the total count was IJC + SJC × (IncFormLen / SkipFormLen) with SJC the skipping junction count, and the model used a logit link, the four composition scores and a shared overdispersion parameter. Standard errors were computed from the numerical Hessian.

### Single-cell fibroblast states

We analysed 145,098 fibroblasts from 78 libraries in five 10x Genomics 3′ single-cell RNA-sequencing datasets of human skin (GEO GSE130973, GSE138669, GSE163973, GSE191067 and GSE249279), comprising normal skin, SSc, hypertrophic scar and keloid, aligned and annotated as described (Gniadecki et al., in press). Integer counts were recovered from the stored normalised matrix as expm1(x) × total UMI / 10^4^. Cells were classified within donors with at least 60 cells by terciles of two measures: the log_2_ ratio of the summed share of 10 universal fibroblast markers (*PI16, COL15A1, DPT, SCARA5, CD34, PCOLCE2, SEMA3C, MFAP5, IGFBP6, CLEC3B*) (Buechler et al., 2021) to 10 myofibroblast markers (*ACTA2, TAGLN, CNN1, MYL9, MYH11, DES, POSTN, THY1, TPM1, TPM2*), and the CytoTRACE 2 potency score (Kang et al., 2025).

Cells in the top tercile of both measures were classed as universal multipotent fibroblasts (UMF; 24,898 cells) and those in the bottom tercile of both as differentiated fibroblasts (31,288 cells). *FBLN2* was quantified as donor pseudobulk counts per million (CPM) in units of at least 20 cells, compared between states within donors by paired Wilcoxon test and between SSc and normal skin within dataset by Mann–Whitney test. Because 3′-biased libraries contain no reads spanning exon 9, splicing could not be measured in single cells. For bulk models we built a reduced universal-to-myofibroblast axis from the eight axis genes present in the bulk exon-level tables, log_2_ of summed CPM of *CD34, COL15A1, SCARA5* and *SEMA3C* minus log_2_ of summed CPM of *TAGLN, MYH11, POSTN* and *THY1*. This axis correlated with the full 20-gene axis across donor-by-subtype pseudobulks (Spearman rho = 0.94) and was added to the four-score model.

### Clinical scores, trial biopsies and splicing regulators

Within SSc patients, exon 9 PSI was correlated (Spearman) with a fibrosis transcript score, the mean log_2_(TPM + 1) of *COL1A1, COL1A2, COL3A1, POSTN, ACTA2, CCN2* and *TGFB1*. In PRESS it was also correlated with mRSS and local skin score. The association with mRSS was then modelled per standard deviation of mRSS by ordinary least squares and beta-binomial regression, with successive adjustment for disease duration, the four composition scores, the fibrosis score and the bulk universal-to-myofibroblast axis. Changes between baseline and week 48 in focuSSced were tested by paired t-test within each arm.

Expression of 48 RNA-binding proteins and splicing factors (including *PTBP1, PTBP2, RBFOX1, RBFOX2, QKI, MBNL1, MBNL2, CELF1, CELF2* and members of the SRSF and HNRNP families) was tested for association with exon 9 PSI within SSc patients in each cohort, adjusted for the four composition scores. P values were corrected by the Benjamini–Hochberg method within the regulator set in each cohort, and a regulator was considered replicated if FDR < 0.05 with the same sign in both cohorts. The same test on 65 non-regulator genes from the same expression table served as a comparator.

### Statistics

Analyses were performed in Python 3 with NumPy, pandas, SciPy and statsmodels. Tests were two-sided. P values are unadjusted except where an FDR is given. Effects of SSc on PSI are given as SSc minus control.

## Declarations

### Data availability

All primary data are available from GEO under accessions GSE130955, GSE231692, GSE130973, GSE138669, GSE163973, GSE191067 and GSE249279.

### Ethics statement

This study analysed de-identified, publicly available sequencing data. Ethical approval and informed consent were obtained by the original studies. No new human samples were collected.

### Competing interests

The authors declare no competing interests.

### Funding

This study was supported by research grants from the Canadian Institutes of Health Research (CIHR, Grant number 496901 to MO and RG), the National Scleroderma Foundation (to MO), Canadian Dermatology Foundation (to RG and MO) and the University of Alberta Department of Medicine Translational Research Implementation Fund (to MO).

### Author contributions

Conceptualization: RG, MO. Data curation: DH. Formal analysis: RG, DH. Writing – original draft: RG. Writing – review and editing: RG, DH, MO.

## Notes

https://www.ncbi.nlm.nih.gov/geo/query/acc.cgi?acc=GSE130955

https://www.ncbi.nlm.nih.gov/geo/query/acc.cgi?acc=GSE231692

https://www.ncbi.nlm.nih.gov/geo/query/acc.cgi?acc=GSE130973

https://www.ncbi.nlm.nih.gov/geo/query/acc.cgi?acc=GSE138669

https://www.ncbi.nlm.nih.gov/geo/query/acc.cgi?acc=GSE163973

https://www.ncbi.nlm.nih.gov/geo/query/acc.cgi?acc=GSE191067

https://www.ncbi.nlm.nih.gov/geo/query/acc.cgi?acc=GSE249279

### Competing Interest Statement

The authors have declared no competing interest.

