## Supplementary Figures for "*FBLN2* exon 9 skipping shifts fibulin-2 towards its short isoform in systemic sclerosis skin"

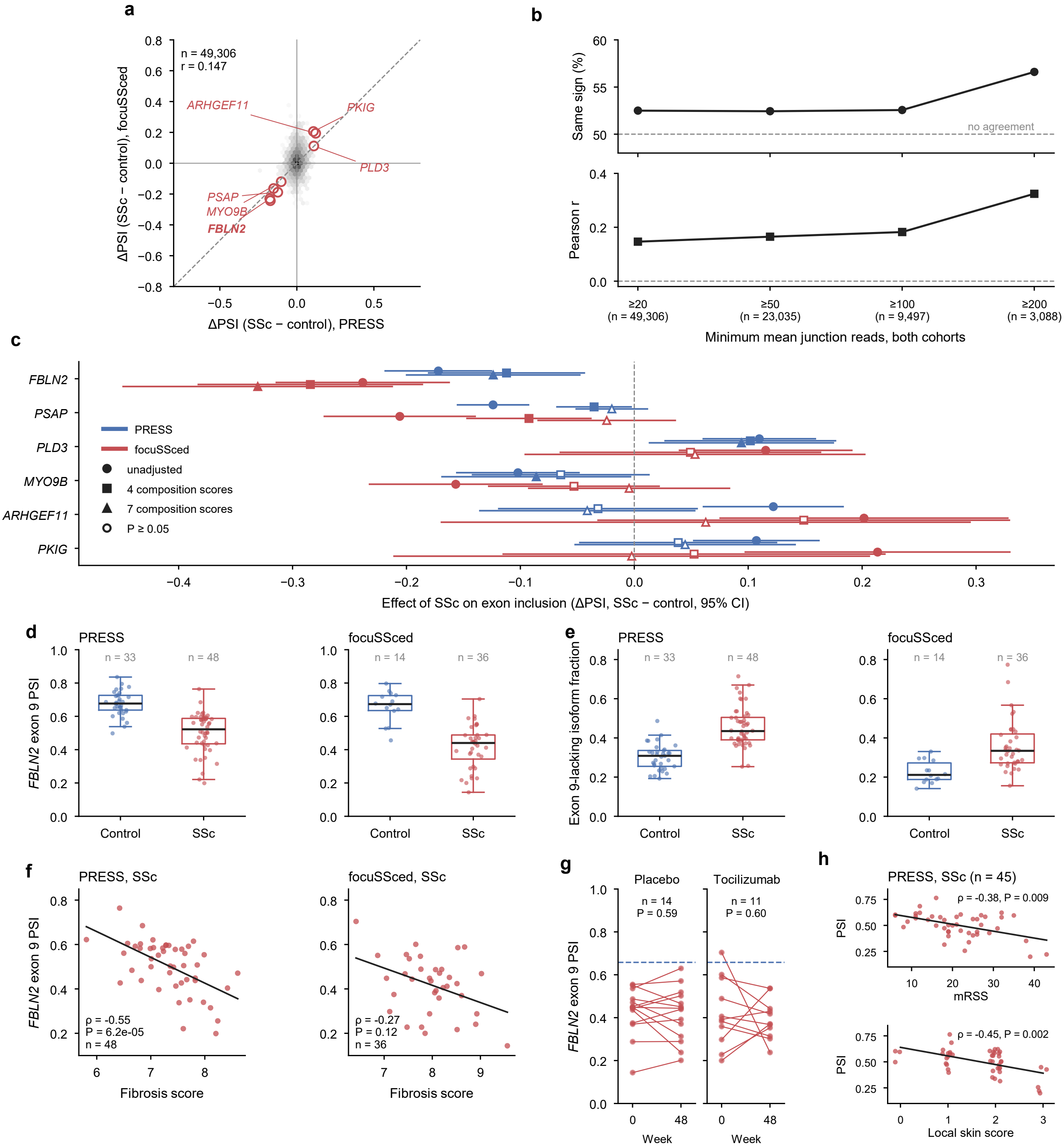



**Figure 1. Cross-cohort replication of exon skipping in SSc skin isolates *FBLN2* exon 9.** **(a)** ΔPSI (SSc minus control) for coordinate-matched skipped-exon events ($\geq 20$ junction reads and non-zero ΔPSI in both cohorts). Open circles mark the eight events in six genes with FDR $< 0.05$ and $|\Delta\text{PSI}| > 0.1$ in the same direction in both cohorts (sign concordance $P < 10^{-4}$ vs. 10,000 gene-block sign-flip permutations). **(b)** Directional concordance (top) and Pearson $r$ (bottom) by minimum mean junction coverage (dashed lines, null expectation). **(c)** SSc effect on exon inclusion for the six replicated genes (principal 141-bp event for *FBLN2*), unadjusted (circles) or adjusted for four (squares) or seven (triangles) composition scores (bars, 95% CIs; open symbols, $P \geq 0.05$). **(d)** *FBLN2* exon 9 PSI by cohort and diagnosis. **(e)** Proportion of *FBLN2* abundance assigned by Salmon to the exon 9–lacking isoform (ENST00000295760). **(f)** Exon 9 PSI versus fibrosis score (*COL1A1*, *COL1A2*, *COL3A1*, *POSTN*, *ACTA2*, *CCN2*, *TGFB1*) in SSc patients (Spearman $\rho$). **(g)** Exon 9 PSI at baseline and week 48 in focuSSced placebo ($n = 14$ pairs) and tocilizumab ($n = 11$ pairs) arms (dashed line, control mean; paired *t*-test). **(h)** Exon 9 PSI versus modified Rodnan skin score (top) and local biopsy-site skin score (bottom) in PRESS ($n = 45$). Box plots show median and IQR (whiskers, 1.5 × IQR; points, individual samples). PRESS: 33 controls, 48 SSc; focuSSced: 14 controls, 36 untreated baseline SSc. PSI values are not compared between cohorts due to library and intronic content differences.

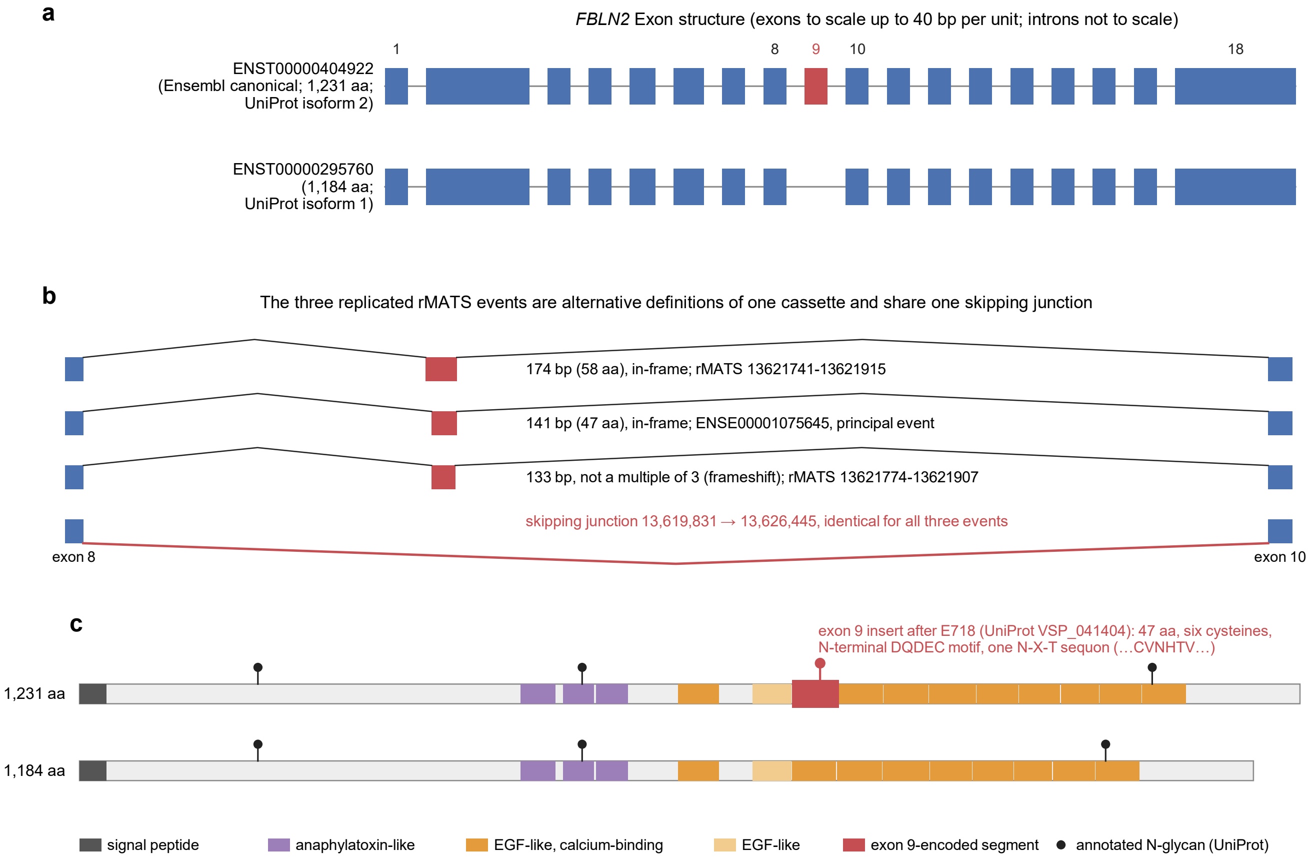


**Supplementary Figure S2. Structure of the *FBLN2* exon 9 cassette. (a)** Exon organization of ENST00000404922 (Ensembl canonical transcript; 1,231 amino acids [aa]; exon 9 included) and ENST00000295760 (1,184 aa; exon 9 skipped). Exons are drawn to scale up to 40 bp per unit; introns are not to scale. **(b)** Alternative rMATS boundary definitions of the replicated cassette exon - 174 bp, 141 bp (ENSE00001075645, the principal event), and 133 bp - all sharing the same exon 8–to–exon 10 skipping junction (chr3:13,619,831→13,626,445). **(c)** Domain architecture of fibulin-2 with and without exon 9 as annotated in UniProt P98095; the 47 exon 9-encoded residues are inserted after Glu-718 (VSP_041404) and harbor six cysteines, an N-terminal DQDEC motif, and a single N-X-T glycosylation sequon (red marker). Genomic coordinates refer to GRCh38.
